# Longitudinal cytogenetic and genomic profiling in newly diagnosed myelodysplastic syndrome

**DOI:** 10.64898/2026.12.18.775126

**Authors:** Varsha Singh, Alyssa M. Klein, Priya D. Velu, Meredith Arterburn, Rebecca Ramesh, Eesha Balar, Michael Bowman, Safoora Deihimi, Jonathan Belman, Andrew Matthews, Selina M. Luger, Martin Carroll, Jennifer J. Morrissette, Sarah J. Skuli, Robert L Bowman

**Author notes:** Correspondence: Robert. L Bowman.

## Abstract

Risk stratification in myelodysplastic syndromes (MDS) is heavily reliant on genomic features at diagnosis. However, the evolution of mutations and cytogenetic profiles and their correlation with leukemic transformation remain poorly understood. We longitudinally profiled 76 patients with MDS using serial cytogenetics and targeted sequencing of 57 myeloid genes, comprising 316 mutational and 387 cytogenetic events over up to 14 years of follow-up. Acquisition of new mutations during follow-up, but not baseline mutational burden, was associated with transformation to secondary acute myeloid leukemia (sAML; 69% vs 32%, *p*=0.004). Integration of mutational and cytogenetic changes defined four evolutionary trajectories: parallel (37%), mutation-only (30%), cytogenetic-only (13%), and stable (20%), with corresponding sAML rates of 71%, 61%, 50%, and 20%, respectively (*p*=0.011). Baseline *DNMT3A* mutations were associated with a stable evolutionary trajectory (*p*=0.047), with 50% of mutated patients showing minimal somatic or karyotypic evolution. In contrast, *TP53* mutant patients were not enriched for any specific evolutionary trajectory despite significant associations with complex karyotype, high-risk IPSS-R, and shorter overall survival. Longitudinal acquisition of genomic alterations, rather than baseline mutational burden or individual mutation status, was associated with leukemic transformation in MDS. Integrating serial mutational and cytogenetic profiling may provide a more informative assessment of disease evolution and warrants prospective evaluation.

## Introduction

Myelodysplastic syndromes (MDS) are clonal hematopoietic stem cell disorders characterized by ineffective hematopoiesis, cytopenias, infections, and a highly variable risk of progression to secondary acute myeloid leukemia (sAML)^1–3^. Recurrent somatic mutations, particularly in epigenetic regulators and spliceosome genes are well described, yet the interplay between mutational and cytogenetic evolution during disease progression remains incompletely understood ^4^. Founding events, including mutations in *ASXL1, DNMT3A*, and *TET2,* frequently persist over time, whereas acquisition of signaling pathway mutations or *TP53* alterations is often indicative of clonal diversification, cytogenetic instability, and adverse evolution ^5^.

Risk stratification guidelines in MDS have relied upon an integration of cellular hematopoietic parameters, baseline cytogenetics, and more recently molecular profiles ^6,7^. Despite the reclassification offered by the molecular international prognostic scoring system (IPSS-M), prognostic value is still derived at diagnosis. While longitudinal studies have evaluated mutational, cytogenetic, or functional changes during disease evolution, few studies have integrated these modalities despite their potential as complementary drivers of disease evolution ^1–3^. Studies of MDS progression have identified recurrent genomic alterations associated with leukemic transformation^8–10^; however, it remains unclear to what extent coordinated genomic evolution precedes leukemia development.

To address these questions, we performed retrospective longitudinal profiling of 76 MDS patients integrating serial mutational, cytogenetic, and treatment exposure data across up to 14 years of follow-up. Our aim was to determine how cytogenetic and mutational changes co-evolve in real-world MDS and whether integrating both modalities defines clinically meaningful evolutionary trajectories. This integrative approach provides mechanistic insight into clonal evolution and translational guidance for risk-adapted management in MDS.

## Materials and methods

### Sample inclusion and clinical parameters

A total of 76 patients newly diagnosed with MDS between 2013-2017 who had at least two serial samples were included for longitudinal analysis. Bone marrow aspirates were collected at diagnosis and subsequent follow-up timepoints (median 3, range 2–11) (***Supplementary Fig 1***). Clinical, morphologic, and cytogenetic information were reviewed and disease classification assigned according to WHO 2022 and IPSS-R/M criteria. including baseline, therapy, HSCT, and progression to sAML. Both IPSS-R and IPSS-M scores were available; however, IPSS-R was used due to fewer missing values (n = 8). IPSS-R categories were further consolidated into low, intermediate, and high-risk groups for downstream comparisons. Samples were excluded based on suboptimal quality with either too few metaphases for reliable cytogenetics or insufficient/degraded DNA for sequencing. These timepoints were omitted from longitudinal analyses to maintain data accuracy. Therapies were classified into four categories: HMA, chemotherapy (Chemo), other therapies (Other) including targeted or supportive regimens, and hematopoietic stem cell transplant (HSCT).

### Library preparation and next generation sequencing

Targeted next-generation sequencing was performed on 57 genes recurrently mutated in myeloid neoplasms using a hybrid-capture–based custom panel. Sequencing was conducted on Illumina platforms (2×150 bp), with a minimum coverage of 500× and analytical sensitivity >2% variant allele frequency (VAF). Genes were grouped functionally into epigenetic regulators (n = 11), splicing factors (n = 7), signaling pathway genes (n = 15), transcription factors (n = 5), cohesion (n = 4), DNA damage repair (n=7) and others (n = 8); *TP53* was analyzed separately due to its distinct clinical relevance (***Supplementary Table 1***). Cytogenetic analysis was performed using standard G-banding and interpreted according to ISCN 2020. Cytogenetic assessment at diagnosis was available for 69 of 76 patients with the remaining patients cytogenetic baseline established at the first available timepoint.

### Classification of clonal evolution

For each patient, mutational evolution was defined based on serial comparison of variant profiles: 1) mutation gain indicated acquisition of one or more new mutations not present at baseline; 2) mutation gain–loss denoted both acquisition and loss events, or loss-only patterns; and 3) cases with no change were categorized as stable. For patients lacking detectable mutations at baseline, the first longitudinal timepoint with detectable mutations was used as the reference, and subsequent evolution was classified accordingly. Karyotypes at each timepoint were first classified into baseline cytogenetic categories with ≥3 abnormalities denoted as complex. For patients undergoing HSCT, evolution was assessed from baseline up to pre-HSCT, and cytogenetic changes post-HSCT were evaluated separately in relation to the pre-transplant clone. Evolution was classified as linear, branched, or stable based on cytogenetic and mutational changes: 1) Linear evolution reflected stepwise accumulation of new mutations or cytogenetic abnormalities, 2) Branched evolution involved both gain and loss of events, including mutational loss or dynamic cytogenetic changes, and 3) Stable evolution was defined by no new mutations and unchanged cytogenetics across timepoints.

### Statistical analysis

Comparisons between categorical groups were performed using Fisher’s exact test. Survival was assessed using Kaplan–Meier analysis with log-rank testing. Multivariable Cox proportional hazards regression was used to identify independent predictors of overall survival; variables were selected a priori based on clinical and biological relevance and included IPSS-R risk group (Low/Intermediate/High), TP53 mutation status, HSCT receipt, and integrated evolutionary trajectory (parallel vs non-parallel). Post-HSCT cytogenetic normalization was defined as achievement of a normal karyotype (46,XX or 46,XY) at the last available post-transplant cytogenetic assessment. Statistical significance was set at α=0.05. All analyses were performed in R version 4.3.2 using the packages tidyverse, survival, survminer, ggplot2, ComplexHeatmap, cowplot, ggalluvial, and fishplot.

## Results

### Comprehensive longitudinal profiling reveals the baseline architecture of MDS

We characterized the longitudinal genomic, cytogenetic, and clinical landscape of 76 MDS patients, comprising 316 mutations and 387 cytogenetic events, and documented treatment events (0–11 number of treatments per patient) ***(Supplementary Fig. 1).*** This framework allowed us to define patterns of molecular and cytogenetic evolution over time.

The most common mutated genes remained consistent from diagnosis along longitudinal sampling, with *ASXL1* (n=20→25), *TP53* (n=15→19), *DNMT3A* (n=13→16), and *TET2* (n=12→14) (***Figure 1A***). Epigenetic regulators (*ASXL1*, *TET2*, *DNMT3A*) remained largely stable (82% of cases) across serial timepoints supporting their role as founder events, whereas signaling genes like *KRAS* were frequently acquired, marking secondary sub-clonal expansion during progression (***Figure 1B*, *Supplementary Fig 2A-E)***. Cytogenetically, monosomy 7, del(7q), del(20q), del(5q), and trisomy 8 were most prevalent at baseline. Trisomy 8 showed the most dynamic acquisition, rising from 8% (6/76) at diagnosis to 20% (15/76) at follow-up (***Figure 1C***). *TP53* mutations co-occurred with nearly all major cytogenetic abnormalities, consistent with its role in promoting genomic instability. In contrast, *U2AF1* mutations were enriched in del(20q) (4/11, *p*=0.013), while *SRSF2* mutations clustered with trisomy 8 (5/10, *p*=0.022) suggesting distinct evolutionary pathways (***Figure 1D***). Together, these findings establish a multidimensional baseline architecture that allowed us to track clonal evolution and link longitudinal genomic behavior to clinical outcomes.

**Figure 1.**
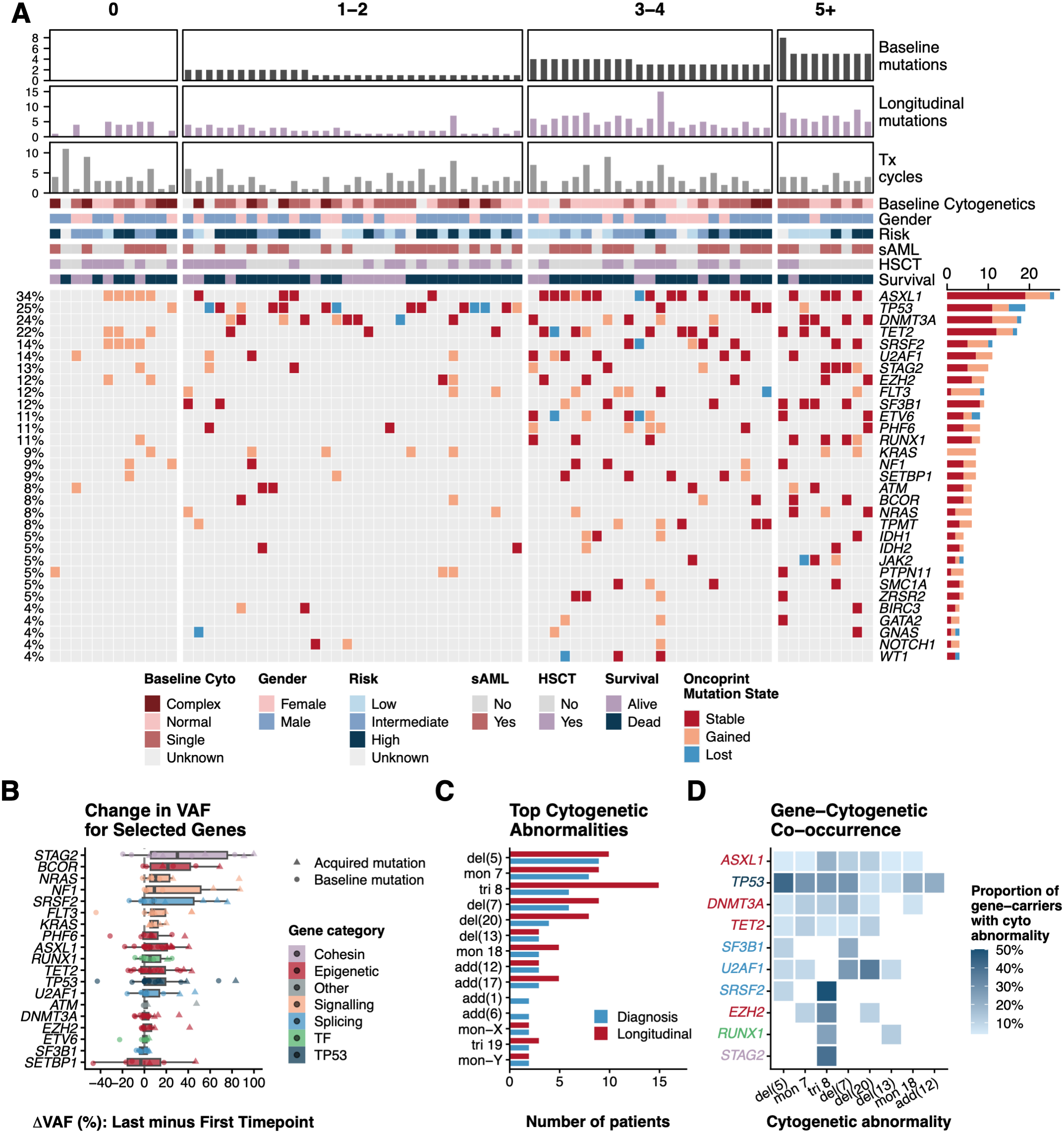
Genomic and cytogenetic landscape of 76 patients with MDS across serial timepoints. **(A)** Oncoprint of somatic mutation states across all 76 patients. Genes (rows) are ordered by frequency, with the percentage of patients and a stacked bar of mutation state shown for each gene, and patients (columns) are split by baseline mutation count (0, 1-2, 3-4, and 5 or more). Each cell shows the mutation state: stable (present at baseline and throughout follow-up), gained (acquired during follow-up), or lost (present at baseline but subsequently undetectable). Top bar plots show baseline mutation count, longitudinal mutation count, and number of treatment cycles per patient. Annotation bars show baseline cytogenetics (normal, single, complex, unknown), gender, IPSS-R risk group, sAML transformation, HSCT status, and survival status. **(B)** Boxplots with individual points showing the change in VAF (last minus first timepoint) per patient and gene for the most frequently mutated genes. Mutations acquired during follow-up are assigned a first-timepoint VAF of 0. Circles, baseline mutations; triangles, acquired mutations; positive values indicate expanding clones. Genes are ordered by median change and colored by functional category. **(C)** Number of patients with each of the most frequent cytogenetic abnormalities at diagnosis (blue) and at any longitudinal timepoint (red), ranked by longitudinal frequency. **(D)** Heatmap showing, for each of the top mutated genes, the proportion of mutation carriers who also carry each of the most frequent cytogenetic abnormalities (color scale).

### Mutation and cytogenetic evolution patterns distinguish linear from branched clonal trajectories

Next, we evaluated how mutations evolved over time to define linear versus branched evolutionary trajectories. Genomic evolution was identified in 51/76 patients (67.1%). Mutation gain was the most common trajectory (29/76, 38%), followed by mixed gain–loss patterns (22/76, 28.9%) consistent with linear and branched evolution respectively (***Figure 2A***). Mutation evolution pattern was significantly associated with leukemic transformation (*global p=0.02*), with mutation gain (72.4%,21/29 vs 27.5%,8/29) patterns enriched in patients who developed sAML, whereas stable mutation profiles were more frequent in non-transforming cases (28.5%,6/21 vs 71.4%,15/21) *(p=0.002, adj. p=0.013, pairwise)* (***Figure 2B***). Interestingly, patients who acquired at least one new mutation during follow-up had significantly higher rates of sAML transformation than those with stable mutational profiles (33/48, 69% vs 9/28, 32%; *p*=0.004; ***Figure 2C***). In contrast, baseline mutation count did not predict sAML transformation (*p*=0.34), indicating that dynamic mutation acquisition rather than baseline burden drives leukemic progression. Mutation evolution patterns were not significantly associated with overall survival (*log-rank p=0.83*; ***Supplementary Fig 2F)***. Together, these findings suggested that disease evolution extends beyond mutational trajectories alone, prompting evaluation of cytogenetic alterations as a complementary evolutionary axis.

**Figure 2.**
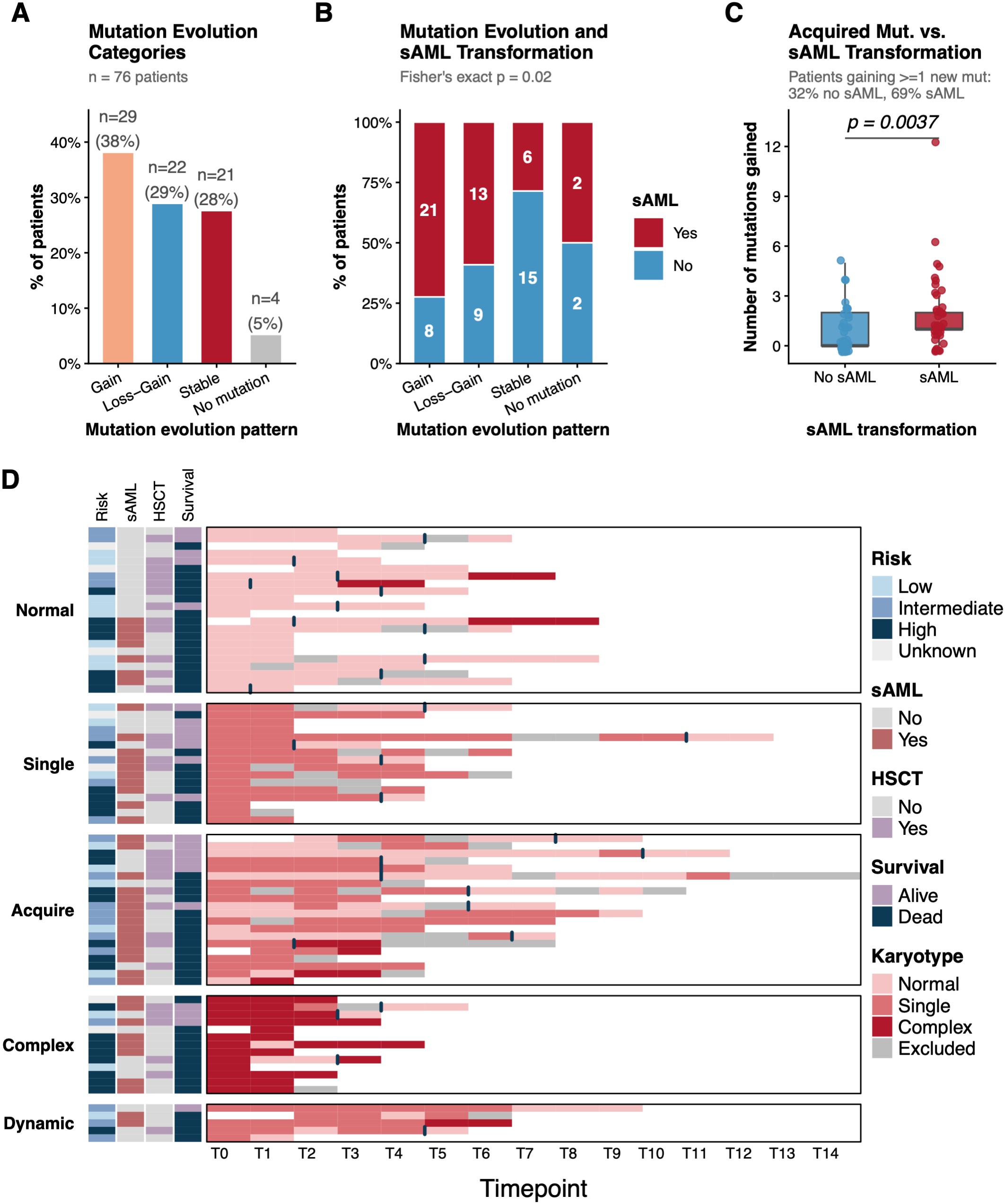
Mutational and cytogenetic evolution and their association with sAML transformation. **(A)** Frequency of four mutational evolution categories across 76 patients: gain (n=29, 38%), loss-gain (n=22, 29%), stable (n=21, 28%), and no mutation (n=4, 5%). **(B)** Proportion of patients with sAML transformation within each mutational evolution category; numbers within bars are patient counts. Global Fisher’s exact test p=0.02. Transformation occurred in 21/29 patients (72%) with gain and 6/21 (29%) with stable mutation profiles (pairwise p=0.002, adjusted p=0.013). **(C)** Number of mutations gained per patient in patients without and with sAML transformation (Fisher’s exact p=0.0037). Overall, 33/48 patients (69%) who acquired at least one mutation transformed, compared with 9/28 (32%) with stable profiles (Fisher’s exact p=0.004). **(D)** Longitudinal cytogenetic heatmap showing karyotype class at each timepoint (T0-T14) for all 76 patients, grouped by cytogenetic evolution category (normal, single, acquire, complex, dynamic) and ordered by overall survival within each group. Light pink, normal; red, single abnormality; dark red, complex; grey, excluded sample; white, no data. For HSCT recipients, a vertical tick marks the first post-transplant cytogenetic assessment. Left annotation bars show IPSS-R risk, sAML status, HSCT status, and survival.

To characterize cytogenetic evolution, patients were categorized as having persistently normal cytogenetics, stable single abnormalities, stable complex karyotypes, acquisition of new abnormalities, or dynamic gain-loss evolution. The most common dynamic cytogenetic pattern was acquisition of new abnormalities (20/76, 26.3%), followed by patients with stable complex karyotypes (13/76, 17.1%), and stable single abnormalities (16/76, 21.0%). Dynamic evolution involving both gain and loss of chromosomal abnormalities was uncommon (5/76, 6.5%; ***Figure 2D***). Persistently normal cytogenetics were observed in 28.9% of patients (22/76). Cytogenetic evolution alone was not associated with MDS risk (*p*<0.31) or sAML progression (*p*<0.09). However, complex karyotypes were enriched in high-risk disease (8/13, 62%) and frequently progressed to sAML (8/13, 62%), whereas normal cytogenetics were predominantly low-risk (8/22, 36%) and non-progressing (15/22, 68%; ***Supplementary Fig. 3A-B***). Among specific cytogenetic abnormalities, trisomy 8 carried the highest sAML transformation rate (6/7, 86%; only two patients with trisomy 8 as the sole abnormality at transformation); ***Supplementary Fig 3C***). Notably, among the 8 patients who lacked baseline mutations but acquired mutations longitudinally, 75% demonstrated complex or dynamic cytogenetic patterns, suggesting that cytogenetic evolution may precede detectable mutational progression in a subset of patients.

### Integrated evolutionary trajectories associate with baseline genetics and therapy response

To explore the interplay between mutational and cytogenetic changes, we integrated both datasets to define four major evolutionary trajectories, parallel evolution (mutation + cytogenetic change) in 28 patients (36.8%), mutation-only evolution in 23 (30.2%), cytogenetic-only evolution in 10 (13.1%), and stable genetics in 15 (19.7%) (***Figure 3A***). As an illustrative example of stable genetics, UPN_864 retained the same five mutations, including expanding *BCOR* and *STAG2* clones, across five timepoints and three cycles of therapy without transformation to sAML (***Figure 3B***). These mutations were not always innocuous stable clones as demonstrated in patient UPN_1199 who acquired new mutations in both BCOR and *STAG2* 4.5 months prior to transformation to sAML. Additionally, stability was not always protective as evidenced by UPN_967 who transformed despite unchanged mutations (***Supplementary Fig 3D***), and UPN_1413 transformed while all three baseline mutations declined on azacitidine (***Figure 3C***). Parallel evolution was identified in several patients with UPN_2012 acquiring new *PDGFRA*, *SF3B1* and *GATA2* variants, re-expansion of a *SETBP1* clone (VAF 2.3% to 45.9%) and transition to complex karyotype, all prior to sAML transformation (***Figure 3D***). Other patients showed clones rising and falling across treatment lines (UPN_2340, ***Supplementary Fig 3E***), suppressed by chemotherapy and re-expanding after HSCT (UPN_1532, ***Supplementary Fig 3F***), emerging under targeted therapy (IDH1 and IDH2 in UPN_2588, ***Supplementary Fig 3G***), and persisting after two transplants (TP53 in UPN_1314; ***Figure 3E***). Across the cohort, we found parallel evolution was enriched among patients who progressed to sAML (20/28, *p<0.01*, ***Figure 3F***), however was not associated with overall survival (*log-rank p< 0.43)*.

**Figure 3.**
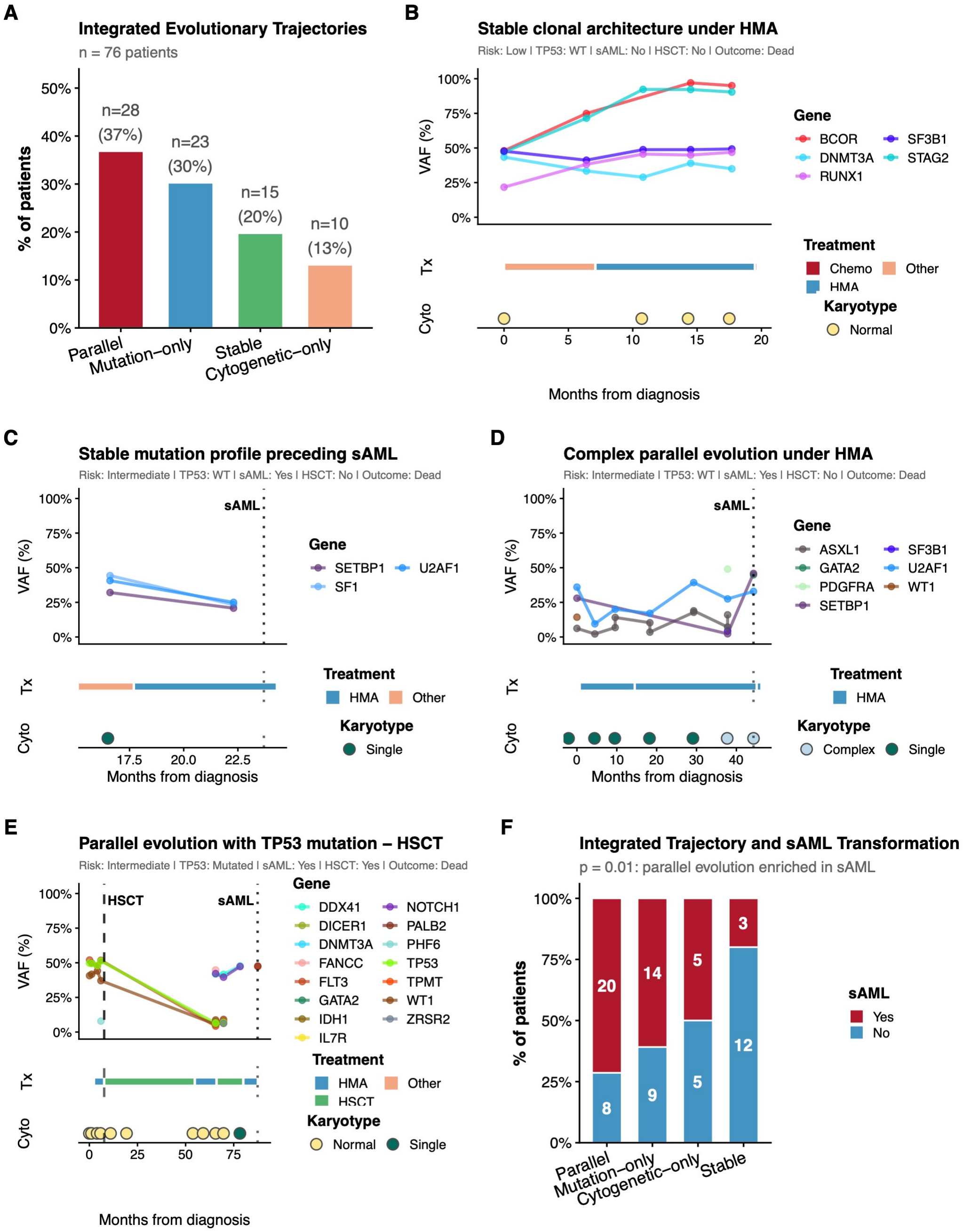
Integrated evolutionary trajectories, representative clonal dynamics, and sAML transformation. **(A)** Frequency of the four integrated trajectories among 76 patients: parallel evolution (n=28, 37%), mutation-only (n=23, 30%), stable (n=15, 20%), and cytogenetic-only (n=10, 13%). Parallel evolution is mutational plus cytogenetic change, mutation-only is mutational change with a stable karyotype, cytogenetic-only is karyotype change with a stable mutation profile, and stable means neither changed. **(B-E)** Fish plots of four representative patients. The upper plot shows variant allele frequency (VAF, %) of each mutated gene (colored lines) against months from MDS diagnosis, the middle bar shows treatment (Tx; red, chemotherapy; blue, HMA; green, HSCT; orange, other), and the lower row shows the karyotype class at each cytogenetic assessment (Cyto). A dotted vertical line marks sAML transformation and a dashed vertical line marks HSCT. **(B)** UPN_864, stable. Five baseline mutations (*BCOR*, *DNMT3A*, *RUNX1*, *SF3B1*, *STAG2*) persisted through supportive care and then HMA, with a normal karyotype. The *BCOR* and *STAG2* VAFs rose from 48% and 47% to 95% and 90%, but no new mutation or karyotype change was detected, and the patient did not transform. **(C)** UPN_1413, stable. Baseline *SETBP1*, *SF1*, and *U2AF1* mutations were detected at two timepoints (16.6 and 22.3 months), with VAFs falling from 32-44% to 21-25% after HMA initiation, karyotype showed a single abnormality, and the patient transformed to sAML at 23.7 months. **(D)** UPN_2012, parallel evolution. Under HMA, *SETBP1* fell from 28% to 2% and re-expanded to 46%; *PDGFRA* and *SF3B1* were acquired at 38 months and *GATA2* at sAML transformation (44 months), *WT1* was lost, and the karyotype progressed from a single abnormality to a complex karyotype at 38 months. **(E)** UPN_1314, with baseline *TP53*, *FLT3*, and *WT1* mutations (VAF 37-52%). The patient underwent two transplants (dashed lines; 7.7 and 66.1 months). Baseline mutations persisted at 4-8% VAF at 66 months, and multiple additional variants were detected after the first transplant, several at VAF of about 40-48%. The karyotype was normal until a single abnormality at 78 months, and sAML transformation occurred at 87.4 months. ( **(F)** Proportion of patients with sAML within each trajectory: parallel 20/28 (71%), mutation-only 14/23 (61%), cytogenetic-only 5/10 (50%), stable 3/15 (20%); Fisher’s exact test across the four categories, p=0.011.

We next asked whether baseline mutational profiles were associated with disease evolution. Patients with baseline mutations in *TP53* (n=15), *ASXL1* (n=20), *DNMT3A* (n=12), *TET2* (n=13), or any of seven splicing-factor genes (n=24) were compared with wild-type counterparts. The distribution of trajectories differed for *DNMT3A (p*=0.047), with stable disease in 50% of mutated vs 14% of wild type patients, and for splicing-factor mutations (*p*=0.030), where no mutated patient had cytogenetic-only evolution (0% vs 19%). No difference was seen for *ASXL1, TP53* or TET2 (*p*≥0.48; ***Figure 4A***). While *TP53* mutation was expectedly associated with complex karyotype (40% vs 11%; *p*=0.017), high-risk IPSS-R (73% vs 35%; *p*=0.041) and shorter overall survival (median 1.56 vs 3.78 years; *p*=0.034), we did not observe a significant difference in evolutionary trajectory (***Figure 4 B-C*)**. In contrast, no individual baseline mutation was associated with sAML transformation (all *p*≥0.22), underscoring that transformation risk was related to evolution during follow-up rather than to the baseline genotype.

**Figure 4.**
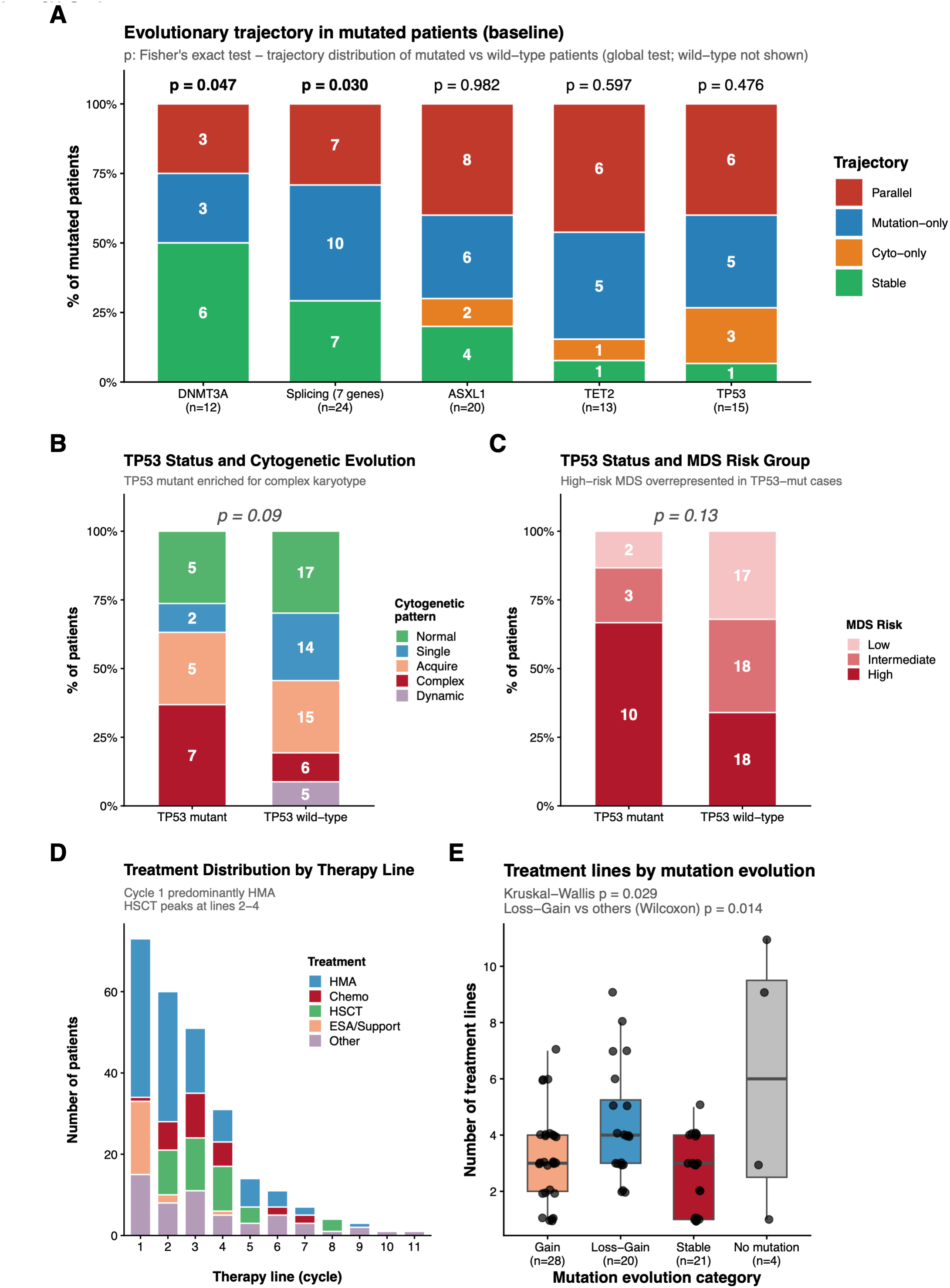
Baseline mutational profiles and treatment exposure. **(A)** Each bar represents patients carrying a mutation at diagnosis in the gene shown (*TP53*, n=15; *ASXL1*, n=20; any of seven splicing-factor genes, n=24; *DNMT3A*, n=12; *TET2*, n=13). The bar is divided by the integrated evolutionary trajectory those patients followed: parallel (red), mutation-only (blue), cytogenetic-only (orange), or stable (green). The p-value above each bar compares the whole four-category trajectory distribution of mutated patients with that of wild-type patients for the same gene (Fisher’s exact test; wild-type patients are not drawn). Splicing-factor genes were *SF3B1*, *SRSF2*, *U2AF1*, *ZRSR2*, *PRPF40B*, *SF1*, and *DDX41*. **(B)** Distribution of cytogenetic evolution patterns in patients with (n=19) and without (n=61) *TP53* mutation. Complex karyotype was more frequent in *TP53*-mutated patients (6/15, 40% vs 7/61, 11%; p=0.017). **(C)** Distribution of IPSS-R risk groups in the same patients. High-risk disease was over-represented in *TP53*-mutated patients (8/11, 73% vs 20/57, 35%; p=0.041). **(D)** Distribution of treatment types across 11 therapy lines, colored by category: HMA (blue), chemotherapy (red), HSCT (green), ESA/supportive (purple), and other (grey). Numbers within bars are patient counts. **(E)** Number of treatment lines by mutation evolution pattern. Each point is one patient (n=73 with at least one recorded treatment line): gain (n=28), loss-gain (n=20), stable (n=21), and no mutation (n=4). Boxes show the median and interquartile range, and whiskers the range excluding outliers. Patients with loss-gain (branched) evolution received more lines (median 4, range 2-9) than patients with gain (median 3, range 1-7) or stable disease (median 3, range 1-5) (Kruskal-Wallis p=0.029; loss-gain vs all others, Wilcoxon p=0.014).

To assess the impact of therapy on evolution, we analyzed longitudinal treatment exposures and clinical outcomes. Treatments were classified into four categories HMA, Chemotherapy, Other, and HSCT based on the specific agents received. HMA was the most common first-line therapy (40/75, 53.3%), and only one patient received intensive chemotherapy (***Figure 4D***). HMA-treated patients were enriched for high-risk disease (61% vs 17%; *p*<0.001), however did not demonstrate a change in evolutionary trajectory compared to all other first-line therapies (n=34; *p*=0.5; ***Supplementary Fig 4A***). Post-HSCT cytogenetic normalization did not differ across trajectories (*p*=1.0), and the proportion of patients with a normal karyotype did not differ significantly between pre- and post-HSCT samples (*p*=0.33; ***Supplementary Fig 4B-C***). Branched gain–loss evolution was associated with greater treatment lines (median 4 vs 3; p=0.014; ***Figure 4E***), consistent with therapy-associated subclonal selection. As expected, high-risk IPSS-R (HR 4.12, 95% CI 1.87– 9.08; *p*<0.001) and *TP53* mutation (HR 2.09, 95% CI 1.16–3.77; *p*=0.015) were independently associated with shorter overall survival in multivariable Cox regression (adjusted for IPSS-R risk, TP53, HSCT and trajectory), whereas parallel evolution was not (HR 0.77, 95% CI 0.44–1.36; *p*=0.37; ***Supplementary Fig 4D***). Collectively these results suggest that baseline genetics and therapeutic pressure are not associated with broad scale evolutionary patterns, yet patients undergoing parallel somatic and cytogenetic evolution are more likely to undergo transformation to sAML.

## Discussion

This study provides a comprehensive longitudinal characterization of integrated mutational and cytogenetic evolution in a real-world MDS cohort, demonstrating that the disease evolution is more complex than can be captured by genomic profiling at diagnosis alone. The recurrent lesions we observed, including mutations in epigenetic regulators (*TET2*, *ASXL1*) and cytogenetic abnormalities such as del(5q), chromosome 7 aberrations and trisomy 8, are concordant with previously published MDS cohorts^11,12^. Notably, mutations in epigenetic regulators remained largely stable across serial assessments, supporting their role as early founder events, whereas signaling pathway mutations, particularly RAS-pathway variants, were more frequently acquired during follow-up, consistent with previous reports that RAS-mutant subclones emerge during progression in both linear and branched evolution^9^ ^13^.

A key finding of this study is that acquisition of new mutations during longitudinal follow-up and not the number of mutations at baseline was associated with sAML transformation. Baseline mutation count did not separate patients who transformed from those who did not, whereas patients who gained mutations transformed more often than those who did not. This is consistent with previously identified patterns of clonal architecture during MDS progression to sAML, where dynamic patterns were associated with greater blast counts ^8^. Our findings suggest that baseline mutational burden alone does not adequately capture the subsequent evolutionary behavior of MDS. Integration of cytogenetic evolution further refined this association, with sAML transformation rates increasing progressively from stable disease to parallel evolution. However, among patients with mutational evolution, additional cytogenetic evolution (parallel versus mutation-only) did not significantly change the frequency of sAML transformation. Furthermore, evolutionary trajectory was not independently associated with overall survival after adjustment for IPSS-R risk, *TP53* status, and HSCT. Comparable patterns have been reported in genomic studies demonstrating that co-evolving structural and sequence variants often define the transition to leukemic acceleration^14,15^. These findings suggest that mutation acquisition is a major component of the genomic changes associated with transformation, while the additional prognostic contribution of cytogenetic evolution remains less clear.

Baseline genotype was associated with distinct pattern of clonal evolution but not to transformation. As expected, *TP53* mutation was associated with complex karyotype, high-risk disease, and shorter survival, in line with its established role in genomic instability. Interestingly, *DNMT3A*-mutated patients were enriched for stable trajectories. This finding is consistent with the persistence of *DNMT3A*-mutant clones at remission in AML^16,17^. Previously we identified that *DNMT3A* mutations were associated with subclonal swapping following induction chemotherapy in AML^16^, suggesting that specific mutations may differentially contribute to genomic evolution depending upon disease stage and therapeutic pressure. The relationship between treatment exposure and genomic evolution provides additional insight into disease dynamics. Patients with branched mutation evolution received more lines of therapy, potentially reflecting evolutionary bottlenecks that permit expansion of pre-existing clones following reduction of the dominant disease clone^13^. Together, these findings suggest that both inherited clonal architecture and therapeutic pressure can shape evolutionary trajectories, although neither baseline genotype nor treatment exposure alone fully explained subsequent leukemic transformation.

Limitations of our study include its retrospective design, modest cohort size, and the absence of ultra-sensitive sequencing or single-cell profiling. Mutation acquisition was assessed across all available samples, including those obtained close to transformation, so some acquisitions may be a consequence rather than a precursor of progression. Seven patients lacked a baseline karyotype, and eight patients without baseline mutations were referenced to their first longitudinal sample. Twelve patients had no baseline mutations on the targeted panel, and only 28 patients had evaluable post-transplant karyotypes. Future studies incorporating higher-sensitivity sequencing approaches, such as unique molecular identifier-based sequencing, and complementary structural-variant profiling, including optical genome mapping, may provide greater resolution of low-burden clones and cryptic genomic alterations ^18–24^.

Together, these findings demonstrate that longitudinal genomic evolution, particularly the acquisition of new mutations and coordinated cytogenetic evolution, is associated with leukemic transformation and provides information not captured by baseline mutation burden alone.

## Acknowledgments

This work is supported by National Cancer Institute grants (R37CA307677-01 to R.L.B.), American Society of Hematology (ASH) Junior Faculty Scholar grants (R.L.B.), a V Foundation grant (to R.L.B), and a Blood Cancer United SCOR award (to M.P.C. and R.L.B). A.M.K was supported by NIH T32 HL07439. We are grateful to all the members of the Bowman lab for discussion.

## Authorship contributions

V.S., J.J.M and R.L.B. conceived and designed the study. A.M.K., S.J.S., P.D.V., R.R., E.B., were responsible for clinical annotation, and clinical data management. V.S., M.A., M.B., and R.L.B. analyzed, interpreted the data and made figures. V.S., and R.L.B. drafted the manuscript. S.M.L., S.D., J.B., A.M., S.L.M., M.C, J.J.M., and R.L.B. provided critical resources, supervision, and scientific guidance. All authors reviewed, edited, and approved the final manuscript.

## Ethics statement

Study conducted in accordance with the relevant guidelines and regulations. The use of deidentified human samples and data collected from the electronic health record received ethical approval from the UPenn Institutional Review Boards (IRB Protocols # 826798). Informed consent was obtained from all participants. All authors declare no relevant competing interests.

## Data Availability Statement

The datasets generated during and/or analysed during the current study are available from the corresponding author on reasonable request.

---

**Supplementary Figure 1.**
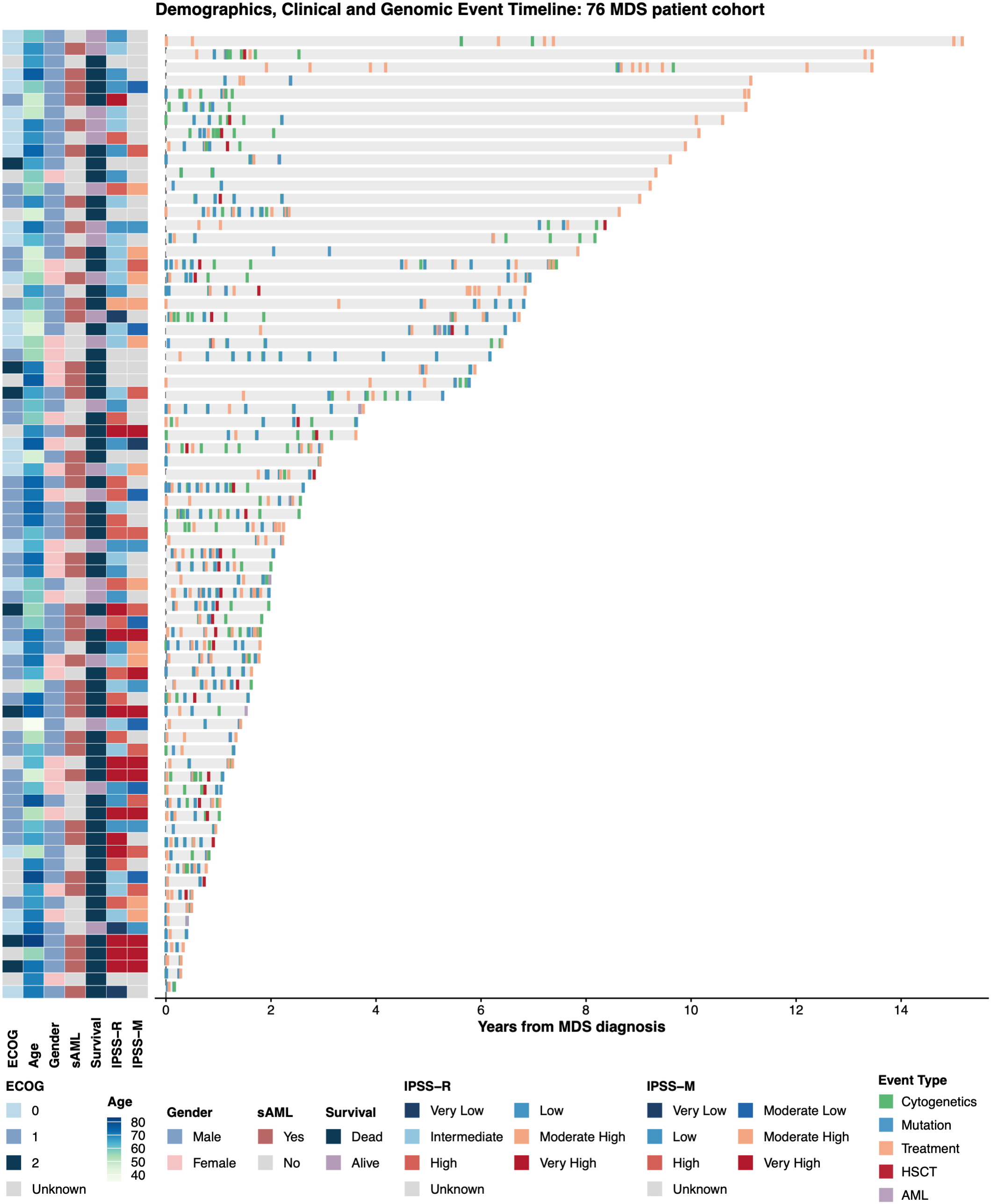
Longitudinal clinical timeline and cohort characteristics. (Patient timeline showing clinical and genomic events for all 76 patients from MDS diagnosis. Each row is one patient, ordered by overall survival, and colored ticks mark events (green, cytogenetic assessment; blue, mutation assessment; orange, treatment; red, HSCT; purple, AML transformation). Left annotation columns show ECOG performance status, age, gender, sAML transformation, survival status, IPSS-R, and IPSS-M. Cohort characteristics (n=76): median age at diagnosis was 66 years (range 35-83); 52 patients (68%) were male and 24 (32%) female. ECOG performance status was 0 in 24 (32%), 1 in 31 (41%), and 2 in 7 (9%), and unknown in 14 (18%). IPSS-R risk was low in 19 (25%), intermediate in 21 (28%), and high in 28 (37%), and missing in 8 (11%). The median number of mutations at diagnosis was 2 (range 0-8): 12 patients (16%) had none, 32 (42%) had 1-2, 23 (30%) had 3-4, and 9 (12%) had five or more. Patients had a median of 2 mutation timepoints (range 1-9) and 4 evaluable cytogenetic timepoints (range 1-12) and received a median of 3 treatment lines (range 0-11). Integrated trajectories were parallel evolution in 28 patients (37%), mutation-only in 23 (30%), cytogenetic-only in 10 (13%), and stable in 15 (20%). During follow-up, 42 patients (55%) developed sAML, 34 (45%) underwent HSCT, and 54 (71%) died (median overall survival 3.3 years).

**Supplementary Figure 2.**
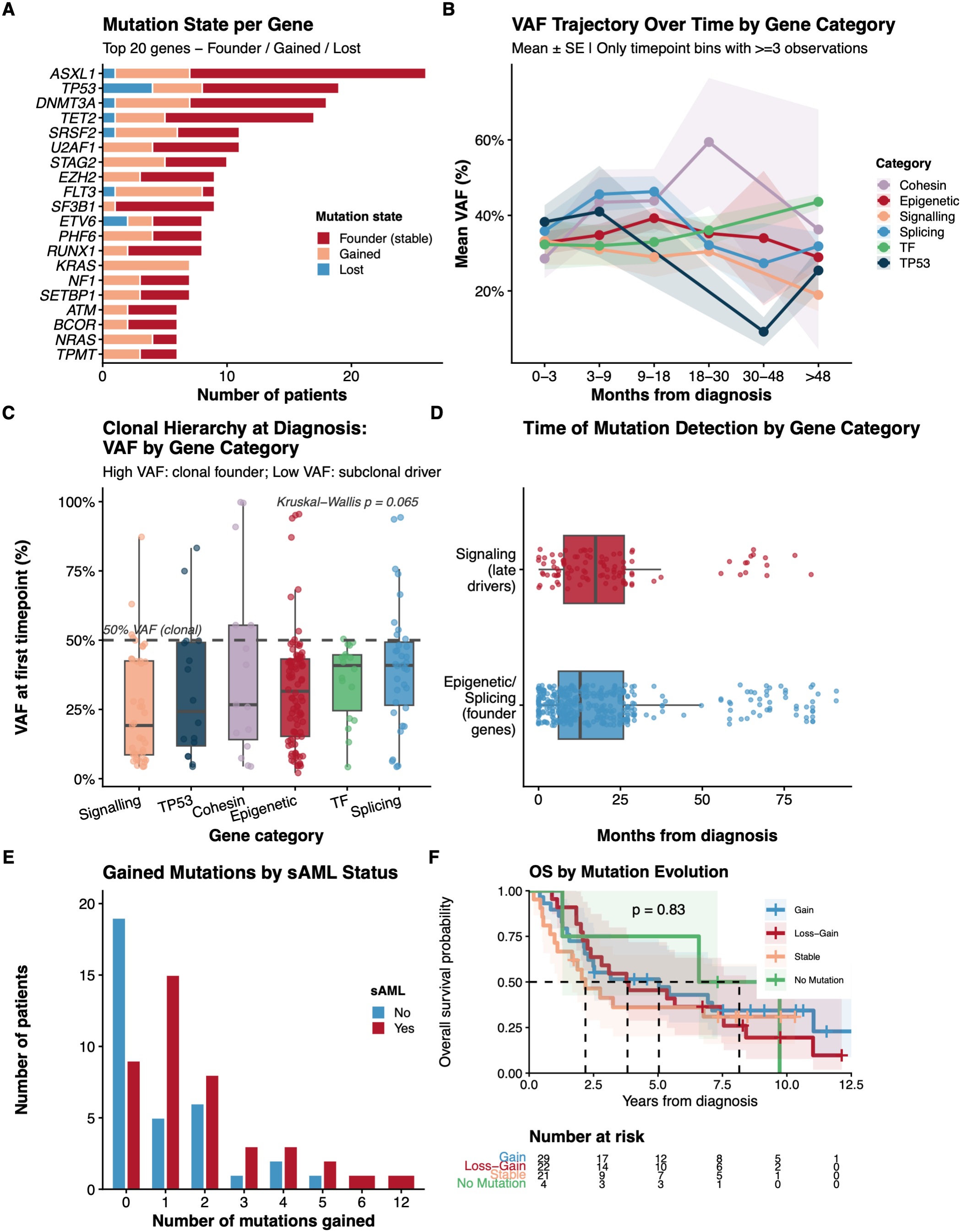
Extended mutational analysis. **(A)** Number of patients carrying a mutation in each of the 20 most frequently mutated genes, divided by mutation state: founder (stable), gained, or lost. **(B)** Mean VAF (+/-SE) over time by gene category; only time bins with at least three observations are shown. **(C)** VAF at the first timepoint by gene category; the dashed line marks 50% VAF (Kruskal-Wallis p=0.065). **(D)** Time of first mutation detection (months from diagnosis) for signaling genes (late drivers) versus epigenetic and splicing genes (founder genes). **(E)** Number of mutations gained per patient in patients who did (red) and did not (blue) develop sAML, supporting Fig. 2C. **(F)** Kaplan-Meier overall survival by mutation evolution category (gain, loss-gain, stable, no mutation); log-rank p=0.83. Numbers at risk are shown below the x-axis.

**Supplementary Figure 3.**
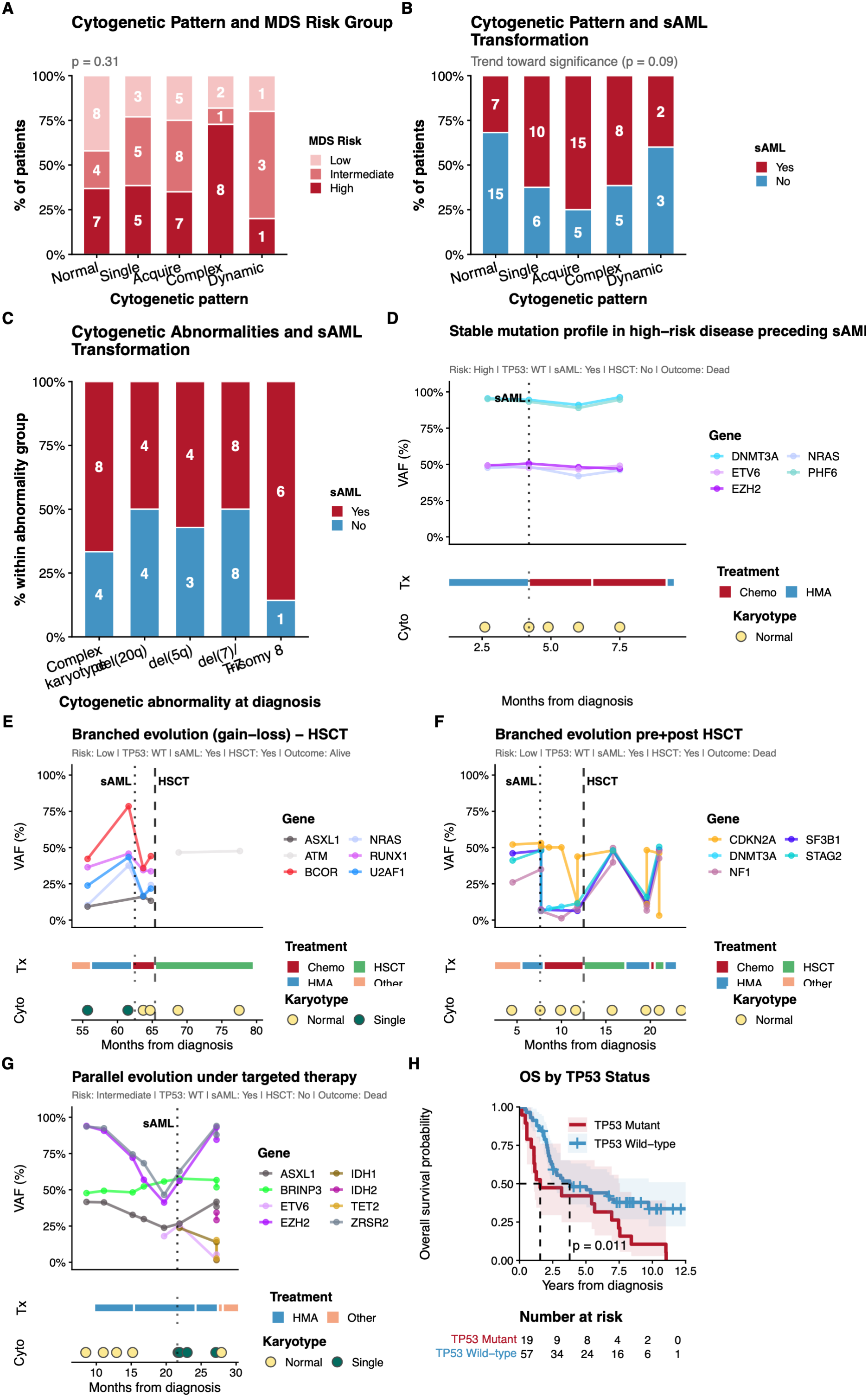
Extended cytogenetic analysis, additional patient trajectories, and TP53 and survival. **(A)** Distribution of MDS risk group (low, intermediate, high) across cytogenetic evolution patterns (normal, single, acquired, complex, dynamic); p=0.31. **(B)** Proportion of patients with sAML transformation within each cytogenetic evolution pattern; the difference was not significant (p=0.09). **(C)** Proportion of patients with sAML transformation among those with each cytogenetic abnormality at diagnosis: complex karyotype, del(20q), del(5q), del(7q)/monosomy 7, and trisomy 8. **(D-G)** Fish plots of additional patients, using the same conventions as Fig. 3B-E. **(D)** UPN_967, stable. Five baseline mutations (*DNMT3A* and *PHF6* at about 95% VAF; *ETV6*, *EZH2*, and *NRAS* at 42-50%) were stable across four timepoints with a normal karyotype in a high-risk patient, who transformed to sAML at 4.2 months. **(E)** UPN_2340, mutation-only evolution. All five baseline mutations rose at sAML transformation (62 months; *BCOR* 42% to 79%), fell after chemotherapy, and were undetectable after HSCT (65 months); *ATM* (VAF about 47%) was detected only after HSCT. **(F)** UPN_1532, mutation-only evolution. *DNMT3A* (8-9% VAF) was acquired before HSCT alongside four baseline mutations (*CDKN2A*, *NF1*, *SF3B1*, *STAG2*). Mutation VAFs were suppressed by chemotherapy and re-expanded to about 40-50% after HSCT; sAML transformation occurred at 7.6 months and HSCT at 12.5 months. The karyotype was normal at all assessments. **(G)** UPN_2588, parallel evolution. *ETV6* was acquired at 20 months and *IDH1* at 22 months on decitabine plus venetoclax, and *IDH2* and *TET2* at 27 months after ivosidenib-based therapy. The karyotype was normal until a single abnormality at 22 months, coinciding with sAML transformation (21.6 months). **(H)** Kaplan-Meier overall survival of patients with (n=15) and without (n=61) a baseline *TP53* mutation (median 1.56 vs 3.78 years; log-rank p=0.034). Shaded areas are 95% confidence intervals, and numbers at risk are shown below the x-axis.

**Supplementary Figure 4.**
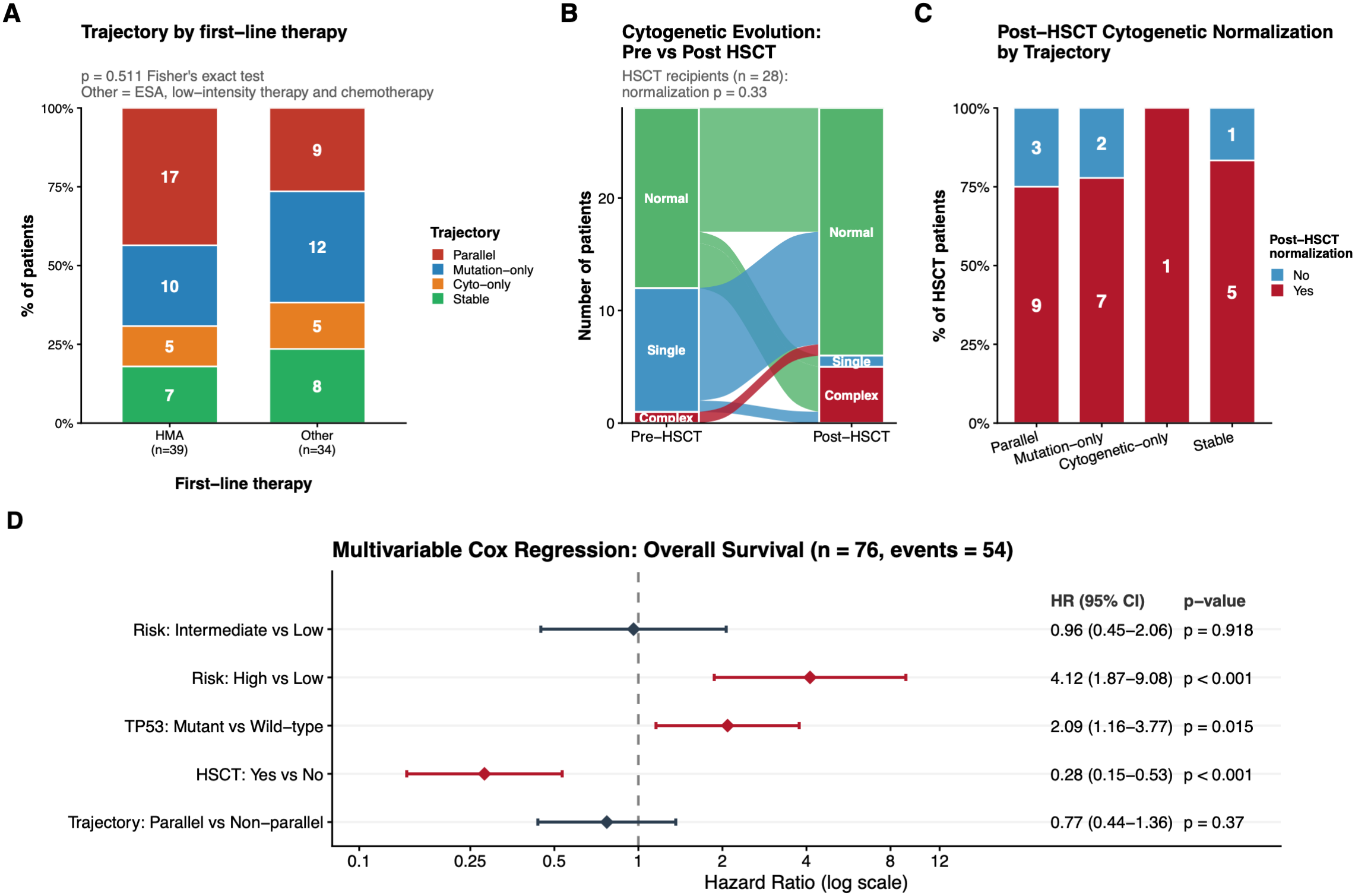
First-line therapy, post-transplant cytogenetics, and multivariable survival analysis. **(A)** Distribution of integrated trajectories among patients whose first-line treatment was an HMA (n=39) or any other therapy (n=34; predominantly ESA and low-intensity treatment, plus one patient who received intensive chemotherapy). The distribution did not differ between groups (Fisher’s exact test, p=0.51). **(B)** Alluvial diagram showing karyotype class at the last pre-HSCT and last evaluable post-HSCT cytogenetic assessment in 28 HSCT recipients with paired data; flow width is proportional to patient numbers. The proportion with a normal karyotype did not change significantly (paired analysis, p=0.33). **(C)** Post-HSCT cytogenetic normalization among the 28 recipients by integrated trajectory: parallel 9/12 (75%), mutation-only 7/9 (78%), cytogenetic-only 1/1, stable 5/6 (83%); Fisher’s exact p=1.0. **(D)** Forest plot of multivariable Cox proportional hazards regression for overall survival (n=76, 54 events). Points are hazard ratios (HR) and error bars 95% confidence intervals; red indicates p<0.05 and dark grey non-significant associations. The dashed vertical line marks HR=1. Model C-statistic=0.72.

**Supplementary Table 1:** Gene categorization.

| **Gene** | **Category** |
|---|---|
| *NF1, JAK2, FLT3, NRAS, PTPN11, IL7R, KIT, RIT1, NOTCH1, CSF3R, KRAS, CBL, PDGFRA, CARD11, GNAS* | Signaling |
| *ASXL1, DNMT3A, TET2, EZH2, PHF6, BCOR, 1DH1, IDH2, BIRC3, TBL1XR1, FBXW7* | Epigenetic |
| *ATM, POT1, FANCM, FANCC, DICER1, PALB2, FANCG* | DNA Damage repair |
| *SF3B1, U2AF1, SRSF2, ZRSR2, SF1, PRPF40B, DDX41* | Splicing |
| *RUNX1, ETV6, GATA2, CEBPA* | Transcription Factor |
| *STAG2, SMC1A, BCORL1, RAD21* | Cohesion |
| *SETBP1, WT1, NPM1, CDKN2A, BRINP3, MYCN, CDH2, MYC* | Other |
| *TP53* | *TP53* |

